# Intermittent Poly (I:C) treatment generates neuroprotective innate immunity against tau-dependent neurodegeneration

**DOI:** 10.64898/2026.12.18.775274

**Authors:** Manmeet Singh, Jerry Alonso, Mary Estafanous, Pranathi Murthy, Steven M Paul, Anil G Cashikar

## Abstract

**INTRODUCTION:** Innate immune activation of microglia is thought to drive the neuroinflammation characteristic of tauopathies such as Alzheimer’s disease. We hypothesized that systemic administration of poly(I:C), a double-stranded RNA mimic that activates TLR3 and MDA5 and induces microglial inflammatory mediators, would worsen tau-dependent neurodegeneration.

**METHODS:** Female P301S mutant tau transgenic mice expressing human APOE4 (TE4 mice) and APOE4 littermates lacking the P301S transgene (E4 mice) received poly(I:C) (10 mg/kg) or vehicle (saline) every 15 days from 7 to 9 months of age, with outcomes assessed 15 days after the final treatment. We evaluated nesting behavior, brain atrophy, hippocampal neuronal layer thickness, tau phosphorylation, microglial and astrocyte activation and bulk hippocampal transcriptomics.

**RESULTS:** Contrary to our hypothesis, poly(I:C)-treated TE4 mice showed improved nest-building behavior, markedly reduced hippocampal and entorhinal/piriform cortical atrophy, attenuated astrocyte and microglial activation, and near-normalization of tau-associated hippocampal gene expression, despite unchanged phosphorylated tau immunoreactivity. Poly(I:C) treatment produced no neuropathological changes or hippocampal differential gene expression in E4 mice. Thus, repeated intermittent poly(I:C) treatment appears to reprogram the innate immune response to tau, resulting in an anti-inflammatory and neuroprotective state.

## 1. BACKGROUND

Neuroinflammation is a neuropathological hallmark of tauopathies such as Alzheimer’s disease (AD) and is characterized by activation of both microglia and astrocytes, as well as infiltration of peripheral immune cells into the brain [1]. Genetic studies support a causal role for microglia and innate immunity in AD pathogenesis: several important AD risk loci occur in genes expressed predominantly in microglia, including APOE, TREM2, PLCG2, ABI3, SHIP1, MS4A4A, and CD33 [2-5]. Many of these genes regulate microglial responses to pathogens and inflammatory stimuli. Consistent with these genetic findings, accumulating evidence indicates that neuroinflammation is not simply a response to amyloid and tau pathology but actively contributes to synaptic loss, brain atrophy, and cognitive decline [6]. Individuals with substantial amyloid plaque burden but little neuroinflammation can exhibit minimal cognitive impairment, whereas PET measures of microglial activation correlate with both cognitive impairment and regional tau burden [7-10]. Moreover, although the anti-amyloid antibodies lecanemab and donanemab provide modest cognitive benefits, no disease-modifying therapy directly targets the neuroimmune mechanisms contributing to AD progression [11, 12].

Both innate and adaptive immune responses are activated in AD and related tauopathies, but their respective contributions to neurodegeneration remain incompletely understood. Studies using transgenic amyloid mouse models have shown that acute activation of innate immunity with Toll-like receptor 3 (TLR3) or TLR4 agonists can either increase or decrease amyloid deposition, depending on the treatment paradigm and model [13-15]. These studies have commonly used polyriboinosinic-polyribocytidylic acid [poly(I:C)] or lipopolysaccharide (LPS) to mimic viral and bacterial inflammatory stimuli, respectively. However, to our knowledge, the effects of such immune stimulation have not been examined in models of tau-dependent neurodegeneration, which may more closely recapitulate the neuronal loss underlying cognitive decline in AD.

Our previous work provides evidence that innate immune pathways can directly modulate tau-dependent neurodegeneration. We recently identified the microglial enzyme cholesterol 25-hydroxylase (CH25H), which converts cholesterol to 25-hydroxycholesterol (25HC), as a mediator of this process [16, 17]. CH25H is upregulated in brain-resident microglia from patients with AD and in P301S tau transgenic (PS19) mice [17]. CH25H and 25HC participate in innate immune defense against viral and bacterial pathogens [18, 19]. Importantly, genetic deletion of Ch25h in PS19 mice markedly reduces tau-dependent neurodegeneration and neuroinflammation, demonstrating that modulation of an innate immune pathway can protect against tau-mediated neuronal injury [17]. CH25H and other inflammatory mediators are strongly induced by poly(I:C) [20], providing a rationale for testing how poly(I:C)-induced innate immune activation influences tau-dependent neurodegeneration.

Poly(I:C) is a synthetic double-stranded RNA (dsRNA) mimic sensed by two distinct innate immune receptors: endosomal TLR3 and cytoplasmic MDA5 [21]. Although these receptors signal through distinct pathways, both induce type I and type III interferons, interferon-stimulated genes, and numerous inflammatory cytokines and chemokines [22-25]. We therefore tested whether poly(I:C) treatment would accelerate or exacerbate tau-dependent neuroinflammation and neurodegeneration in P301S mutant tau × apoE4 (TE4) mice, a robust in vivo model of tau-dependent neurodegeneration [26, 27]

Contrary to our initial hypothesis, intermittent poly(I:C) treatment was markedly neuroprotective. Treatment reduced hippocampal and cortical atrophy as well as markers of microglial phagocytosis and astrogliosis. Neuroprotection was accompanied by normalization of majority of the differentially expressed, predominantly upregulated, genes in the hippocampus of TE4 mice. In contrast, the same treatment did not produce durable changes in gene expression in non-tau E4 mice, suggesting that intermittent poly(I:C) treatment primarily reprograms the innate immune response to the pathogenic tau transgene. Together, these findings reveal that intermittent activation of dsRNA-sensing innate immune pathways can modulate the neuroimmune response to tau, producing an anti-inflammatory state that protects against tau-dependent neurodegeneration.

## 2. MATERIAL AND METHODS

### 2.1. Animals

P301S tau transgenic mice (PS19; strain no. 008169, Jackson Laboratories) containing a transgene of the human P301S tau mutant driven by a mouse prion protein (*Prnp*) promoter [28] were backcrossed to C57BL/6J mice (B6; strain no. 000664, Jackson Laboratories) for more than ten generations. Human-APOE-knock-in mice, APOE4 were generated by replacing the mouse genomic sequence from the translation initiation codon in exon 2 to the termination codon in exon 4 with its human counterparts flanked by loxP sites [29]. Tau(P301S) transgenic mice were crossed with human-APOE4-knock-in mice to generate littermates including tau-transgenic P301S/E4 (abbreviated as TE4 mice) and non-transgenic control APOE4-homozygous mice (abbreviated as E4 mice). All animal procedures and protocols were approved by the Institutional Animal Care and Use Committee at the Washington University School of Medicine.

### 2.2. Poly(I:C) administration

Female E4 and TE4 mice were injected with 10mg/kg of poly(I:C) (Invivogen, Cat # tlrl-pic-5) or an equal volume of saline as vehicle every 15 days beginning at 7 months of age for a total of 4 injections described in Fig 1 A. Animals were euthanized 15 days (∼9 mo old) after the last injection.

**Figure 1.**
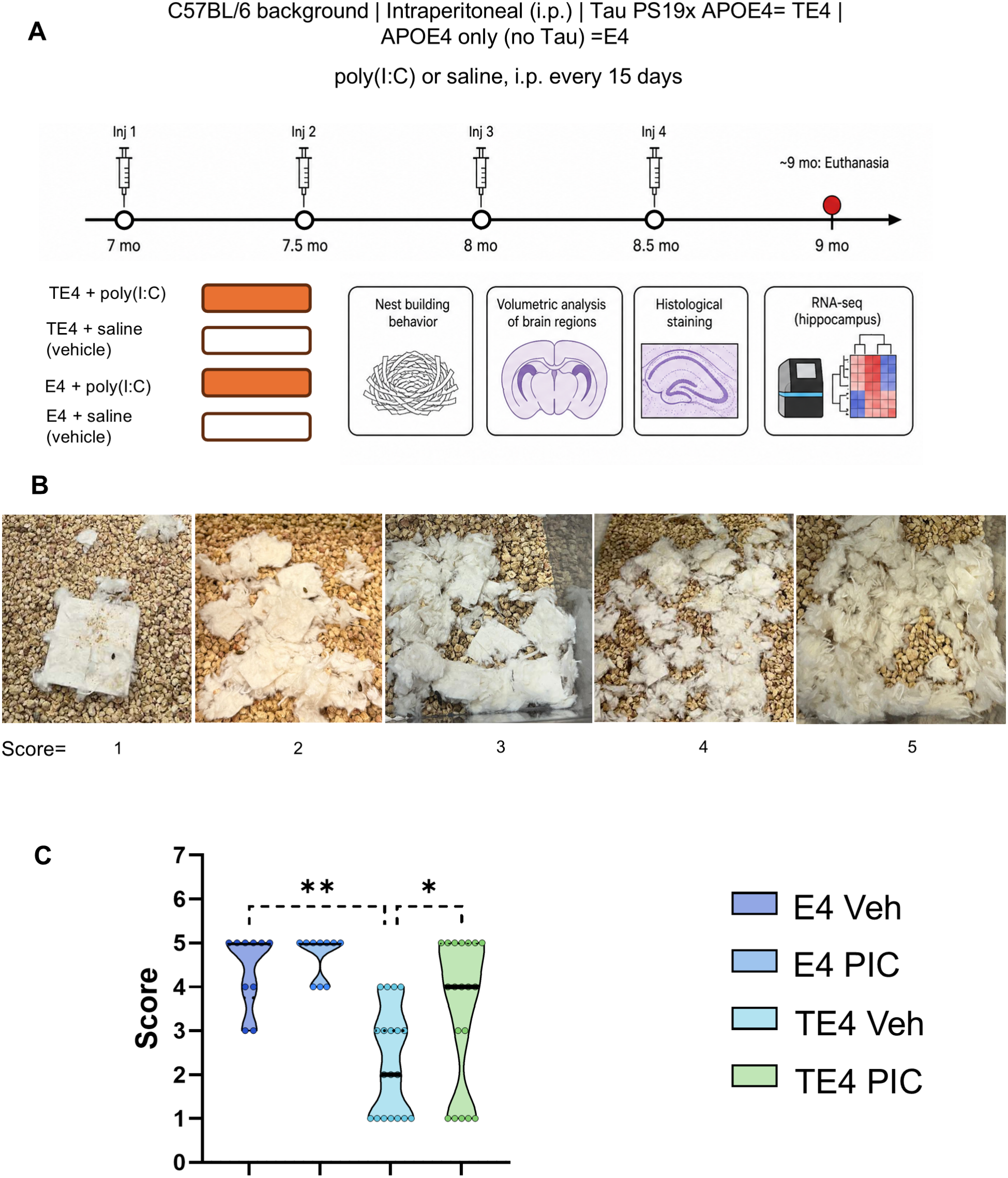
Intermittent poly(I:C) administration improves nest-building behavior in TE4. Experimental layout: Four groups of ∼7-mo-old E4 (n=10) and TE4 mice (n = 20 per group) received either vehicle or poly(I:C). Poly(I:C) (10 mg/kg) or vehicle was administered intraperitoneally (i.p.) every 15 days for 2 months, for a total of four injections(A). 15 days (i.e., ∼9-month-old animals) after the final treatment mice were tested for nest-building behavior and subsequently euthanized for tissue collection and analysis; white circle: inoculation and red circle: endpoint (A). Animals were tested overnight for nest-building behavior (see methods). Representative images of nests at the indicated scoring levels are shown (B). Nest-building scores are presented as violin plots (C). Median score is shown as a thick black line in each group; Data were analyzed with non-parametric Kruskal-Wallis test with Dunn’s multiple comparison test was used for all statistical analysis. *P < 0.05, **P < 0.01, ***P < 0.001, ****P < 0.0001.

### 2.3. Nest-building behavior

Two days before tissue collection, mice were housed individually. Nest-building behavior was assessed as described previously [1, 27, 30]. Briefly, we provided pre-weighed nesting material (four nestlets per cage) in each cage. After overnight housing (typically 16–18 h), nest-building behaviors were assessed and scored by an observer blinded to mouse genotype. A qualitative five-point scale system was used and the score was given based on the percentage of remaining nesting material and shredded conditions as follows: score = 1, nest shredding <25%; 2, 25% to 50% nest shredding; 3, 50% to 90% nest shredding; 4, >90% nest shredding, without a compacted nest; 5, a completely built nest.

### 2.4. Tissue collection

At ∼9 months of age, mice were anesthetized with pentobarbital (i.p. 100 mg/kg) and sacrificed by cardiac perfusion with cold Dulbecco’s PBS. The left hemisphere was collected and fixed in 4% paraformaldehyde (PFA) overnight before being transferred to 30% sucrose and stored at 4°C until they were sectioned coronally at 40 μm on a freezing sliding microtome (HM430; Thermo Fisher Scientific). Sections were stored in cryoprotectant (containing 30% ethylene glycol, 15% sucrose in 0.2M phosphate buffer) solution at −20°C until use. The hippocampus and cortex were dissected from the right hemisphere and kept at −80°C until use for RNA isolation and biochemical analysis.

### 2.5. Volumetric analysis

Every sixth brain section (240 µm between sections), starting rostrally at bregma −1.3 mm to the dorsal end of the hippocampus at bregma −3.2 mm was mounted on slides and allowed to dry overnight at room temperature. The following day, mounted sections were stained with 0.1% Sudan black in 70% ethanol at room temperature for 20 min, then washed in 70% ethanol three times for 1 min. The sections were rinsed in Milli-Q water and a coverslip was placed with Fluoromount-G (0100-01; Southern Biotech). Slides were imaged with the NanoZoomer 2.0-HT system (Hamamatsu Photonics). Hippocampus, posterior lateral ventricle, and entorhinal/piriform cortex areas were blinded to genotype and measured using the NDPview.2 software (Hamamatsu Photonics). The volume for each region of interest was calculated using the following formula: volume =(sum of areas) X 0.24 mm.

### 2.6. Phospho-Tau staining

Three sections (beginning bregma −1.38mm, 960µM apart) per mouse were washed three times in TBS for 5 min and blocked in 0.3% hydrogen peroxide for 10 min. Sections were blocked for 30 mins in blocking buffer containing (3% milk in TBS with 0.25% Triton X-100 (TBSX)). Primary antibody AT8 primary antibody (mouse monoclonal-biotin, 1:500; MN1020B; Thermo Fisher Scientific) was diluted in 1% milk in TBSX, and the sections were incubated at 4°C overnight. The next day, sections were washed in TBS and incubated at room temperature in VECTASTAIN Elite ABC system (PK-6100; Vector Laboratories) for 1 h, followed by another washing step. Sections were developed in DAB solution (D5905; Sigma-Aldrich) for maximum of 10 min. The sections were washed 3 time, mounted on slides, and after drying overnight, the slides were dehydrated in increasing ethanol concentrations (from 50% to 100%) followed by xylene and coverslipped with Cytoseal 60 (8310; Thermo Fisher Scientific). Scanning was done on the NanoZoomer 2.0-HT system. AT8 percentage of area covered in hippocampus and piriform/entorhinal cortex were quantified in the Fiji (image J) software using macro in batch mode.

### 2.7. Immunofluorescence

Free-floating sections (three per mouse, 960 μm apart from each other) were washed three times, 5 min each, in 12-well plates with Netwell inserts (Corning) containing tris-buffered vehicle (TBS). Tissues were blocked and permeabilized in 5% normal goat serum (NGS) in 0.25% Triton X-100 containing TBS (TBSX) for 1 h at room temperature. Tissue was then incubated overnight at 4°C with primary antibodies CD68 (rat monoclonal, 1:400; MCA1957; Bio-Rad), Iba1 (rabbit polyclonal, 1:1000; 019-19741; FUJIFILM Wako’s), GFAP (chicken polyclonal, 1:1,000; ab4674; Abcam). The following day, the sections were washed three times in TBS, followed by 1 h incubation at room temperature in secondary antibodies diluted in TBS (1;1,000; Invitrogen): goat anti-rabbit Alexa 488 (Invitrogen A32731), goat anti-rat Alexa 555 (Invitrogen A21434), goat anti-Chicken Alexa 647 (Invitrogen A21449). Sections were washed with TBS three times and mounted on Fisherbrand Superfrost Plus Microscope Slides (12-550-15; Thermo Fisher Scientific) and then coverslipped using ProLong Glass Antifade Mountant (Cat No: P36984). For quantification, the hippocampus and entorhinal/piriform cortex were scanned in the Nikon Spinning Disk and analyzed with Fiji software version 1.54t using a macro in batch mode. We measured DG and CA1 neuronal layer thickness using the DAPI channel of the respective sections and calculated the average value from two regions per section.

### 2.8. Hippocampal neuronal layer thickness

To calculate neuronal layer thickness two sections (960µm apart) per mouse were stained with DAPI (D1306; Invitrogen) and mounted with Fluoroshield. Images were acquired using the Nikon Spinning Disk. The thickness of the CA1 pyramidal cell layer, and DG granular cell layer, were blinded to genotype and measured by drawing a scale perpendicular to the cell layer at two spots in each slice and taking the average value for each mouse using the Fiji (Image J).

### 2.9. RNA sequencing

Total RNA was extracted from hippocampi tissue using RNAeasy mini kit (Qiagen 74104). Total RNA integrity was determined using Agilent Bioanalyzer or 4200 Tapestation. Library preparation was performed with 10ng of total RNA with a Bioanalyzer RIN score greater than 8.0. ds-cDNA was prepared using the SMARTer Ultra Low RNA kit for Illumina Sequencing (Takara-Clontech) per manufacturer’s protocol at the Washington University Genome Technology Access Center (GTAC). cDNA was fragmented using a Covaris E220 sonicator using peak incident power 18, duty factor 20%, cycles per burst 50 for 120 seconds. cDNA was blunt ended, had an A base added to the 3’ ends, and then had Illumina sequencing adapters ligated to the ends. Ligated fragments were then amplified for 12-15 cycles using primers incorporating unique dual index tags. Fragments were sequenced on an Illumina NovaSeq X Plus using paired end reads extending 150 bases. Basecalls and demultiplexing were performed with Illumina’s DRAGEN BCLconvert version 4.3.13. RNA-seq reads were then aligned to the Ensembl GRCh38.113 and GRCm39.113 primary assembly with STAR version 2.7.11b. Gene counts were derived from the number of uniquely aligned unambiguous fragments by Subread:featureCount version 2.0.8. Isoform expression of known Ensembl transcripts were quantified with Salmon version 1.10.0. Sequencing performance was assessed for the total number of aligned reads, total number of uniquely aligned reads, and features detected. The ribosomal fraction, known junction saturation, and read distribution over known gene models were quantified with RSeQC version 5.04.

### 2.10. Differential gene expression analysis

RNA sequencing data was analyzed using Biomni [31]. Briefly, differential expression analysis was performed using the limma package (v3.62.1) [32] in R (v4.4.3). A group-means design matrix was constructed without an intercept (∼0 + Group) to model the four experimental groups. Linear models were fitted to the expression matrix using lmFit, and contrasts were defined using make contrasts for four comparisons:

1. Tau_Veh: TE4_Veh vs E4_Veh (tau genotype effect under vehicle)
2. Tau_PIC: TE4_PIC vs E4_PIC (tau genotype effect under poly(I:C))
3. PIC_TE4: TE4_PIC vs TE4_Veh (poly(I:C) effect within tau transgenic mice)
4. PIC_E4: E4_PIC vs E4_Veh (poly(I:C) effect within non-transgenic mice)

Empirical Bayes variance moderation was applied using eBayes with trend = TRUE, which fits a mean-variance trend appropriate for log2CPM data [33]. Genes were classified as differentially expressed if they met both criteria: absolute log2 fold change > 0.585 (equivalent to 1.5-fold linear change) and Benjamini-Hochberg adjusted p-value < 0.05. Volcano plots were generated with shared x-axis (log2 fold change) and y-axis (−log10 adjusted p-value) scales across all three contrasts to enable direct visual comparison. Genes were colored by significance category: significant (both fold change and p-value thresholds met), p-value-only (adjusted p < 0.05 but fold change below threshold), fold-change-only (fold change above threshold but adjusted p ≥ 0.05), and non-significant. Non-overlapping gene labels were applied using the adjustText algorithm, with the top 8 upregulated and top 8 downregulated significant genes labeled per contrast. Area-proportional Venn diagrams were generated using matplotlib-venn (v1.1.1) to display overlap between Tau_Veh and Tau_PIC DEG sets, with circle sizes proportional to gene set cardinality. Tracking volcano plots were created to visualize the fate of Tau_Veh-classified gene sets (unique vs. common) when projected into the Tau_PIC contrast space. All analyses were performed in R v4.4.3 and Python 3.11. Key R packages: limma v3.62.1, clusterProfiler v4.14.0, org.Mm.eg.db v3.20.0, ggplot2 v4.0.3. Key Python packages: pandas v2.3.1, matplotlib v3.10.5, matplotlib-venn v1.1.1, openpyxl v3.1.5, adjustText.

### 2.11. Gene expression by qPCR

RNA was isolated using RNAesay kit (Qiagen). We corroborated the expression of some genes by synthesizing cDNA with the High-Capacity RNA-to-cDNA kit (Applied Biosystems). For the qPCR reaction mix, PrimeTime probe-based qPCR assays (unless mentioned otherwise) and PrimeTime Gene Expression Master mix (cat. no. 1055771) were obtained from IDT (Integrated DNA Technologies, Inc). qPCR reactions were run using the Fast mode on a QuantStudio 3 Real-Time PCR Instrument (A28131; Applied Biosystems by Thermo Fisher Scientific). Data were normalized against actin (Actb), and the 2^−ΔΔCt^ method was used to calculate relative gene expression values (relative quantity). Primers used are Human *APOE* (Hs.PT.56a.3799446), mouse *Gfap* (Mm.PT.58.29870548.gs), *Clec7a* (Mm.PT.58.42049707), *Ch25h* (Mm.PT.58.42792394.g), *Trem2* (Mm.PT.58.7992121), *Il1b* (Mm.PT.58.42940223), *Tnf* (Mm.PT.58.29509614), *Tgf1b*(Mm.PT.58.11254750), *Stat6* (Mm.PT.58.14084887), and *Cd68* (Taq man Thermo fisher Mm03047343).

### 2.12. Statistics

GraphPad Prism 11 was used to perform statistical analyses. Differences between groups were evaluated by two-way ANOVA tests with post hoc Sidak’s multiple-comparison test (parametric), unless stated or Kruskal–Wallis (non-parametric) multiple comparisons tests. Statistical significance is represented *P < 0.05, **P < 0.01, ***P < 0.001, ****P < 0.0001.

## 3. RESULTS

### 3.1. Intermittent poly(I:C) administration regimen in TE4 mice

Peripheral administration of poly(I:C) to mice has been reported by several investigators to induce an acute innate immune response in the brain [34-36]. To determine whether and for how long acute poly(I:C) administration effects the central immune response in the brain of a mouse model of tau-mediated neurodegeneration, we conducted preliminary experiments in female PS19-APOE4 knock-in mice expressing the P301S mutant tau transgene (TE4 mice) and APOE4 littermates lacking the P301S transgene (E4 mice) (Supp. Fig 1 A). PS19 mice develop age-dependent neuroinflammation and neurodegeneration [28]. APOE4, a major risk allele for LOAD has been shown to accelerate tau pathology and neurodegeneration in PS19 mice [26, 27, 37]. At 24 h following poly (I:C) treatment, we observed marked increases in hippocampal expression of several genes associated with innate immune signaling, including *Ch25h* and *Il1b*. Expression of these genes returned to baseline within 72 h following acute administration of poly(I:C) (Supp. Fig 1B). Interestingly, both *Il1b* and *Ch25h* expression appeared higher in TE4 than in E4 at 24 h following poly(I:C) treatment, suggesting that the tau transgene primed the immune response to poly(I:C).

To understand the consequences of repeated innate immune activation on tauopathy, we designed an intermittent poly(I:C) treatment protocol, as outlined in Fig 1 A. Four groups of ∼7-mo-old E4 (n=10) and TE4 mice (n = 20 per group) received either vehicle (saline) or poly(I:C) (10 mg/kg) every 15 days for 2 mo, for a total of four intraperitoneal (i.p.) injections. At 9 months of age (15 days after the final poly(I:C) administration), mice were assessed for deficits in nest-building behavior and subsequently euthanized for tissue collection and analysis. Because tau-mediated neuroinflammation is expected to have started at 7 months of age in TE4 mice, we reasoned that treatment initiated at this age would test whether intervention is disease-modifying.

### 3.2. Intermittent poly(I:C) administration improves nest-building behavior and reduces brain atrophy

Nest-building behavior was markedly impaired by expression of the mutant P301S tau transgene (Fig 1B, C), consistent with previous studies demonstrating that impaired nesting behavior correlates with neurodegeneration [1, 27]. Vehicle-treated TE4 mice displayed markedly impaired nest-building behavior compared with E4 mice, whereas intermittent treatment with poly(I:C) partially but significantly rescued this behavioral deficit (Fig 1 C).

We next quantified neurodegeneration using volumetric measurements of the hippocampus and entorhinal and piriform cortices (Fig 2 A-C). Unexpectedly, the tau-dependent atrophy of both regions observed in vehicle-treated TE4 mice was significantly reduced following intermittent poly(I:C) treatment (Fig 2 B, C). The increase in ventricular volume observed in TE4 mice was also reduced following poly(I:C) treatment, although this difference did not reach statistical significance. Ventricular volumes in poly(I:C)-treated TE4 mice however were not significantly different from those in either vehicle-treated or poly(I:C)-treated E4 mice (Fig 2 A, D). We next measured the thickness of two hippocampal regions, the dentate gyrus and CA1 region and observed reduced thickness in TE4 mice that was significantly attenuated following poly(I:C) treatment (Fig 2, E, F, G). Together, these findings indicate that intermittent systemic poly(I:C) activation of innate immunity substantially attenuates tau-dependent neurodegeneration in this model.

**Figure 2.**
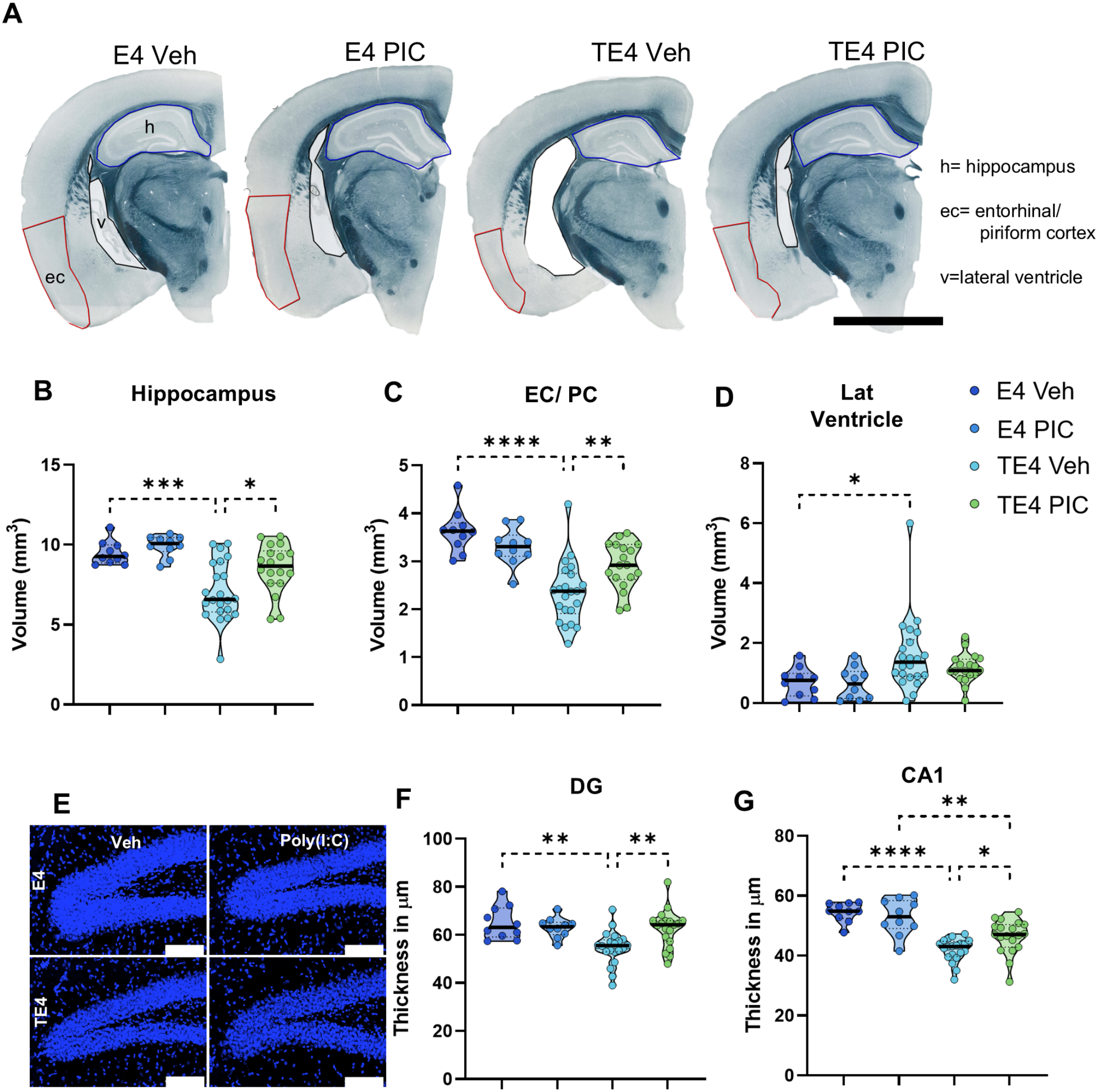
Intermittent poly(I:C) administration reduces brain atrophy in TE4 mice. Representative images (scale bar, 2.5 mm) of 9-month-old vehicle- or poly(I:C)-treated E4 (*n* = 10 per group) and TE4 (*n* = 20 per group) mouse brain sections stained with Sudan black (A) Brain regions including hippocampus (blue outline), entorhinal/piriform cortex (red outline), and lateral ventricle (grey outline) are shown in each representative image in A. Brain volume analysis of the hippocampus (B), entorhinal/piriform cortex (C), and lateral ventricle (D) is shown as violin plots with individual samples. Median volume is shown as a thick black line, and quartiles as thin dotted lines. Data were analyzed with two-way ANOVA and used Sidak’s multiple-comparison test. *P < 0.05, **P < 0.01, ***P < 0.001, ****P < 0.0001.

### 3.3. Intermittent poly(I:C) administration significantly affects activation of microglia and astrocytes, but not tau pathology in TE4 mice

We next assessed tau pathology and glial responses by immunohistochemistry (IHC). As expected, phosphorylated tau (p-tau; Ser202/Thr205; AT8) immunoreactivity was markedly increased in TE4 compared with E4 brain tissue (Supp. Fig 2). However, poly(I:C) treatment did not significantly decrease AT8 immunoreactivity in either the hippocampus or the entorhinal/piriform cortices of TE4 mice (Supp. Fig 2 A-C). GFAP and IBA1 immunoreactivity, markers of astrocytes and microglia, respectively, were significantly increased in TE4 compared with E4 mice (Fig 3). Interestingly, we observed a significant decrease in GFAP immunoreactivity upon poly(I:C) treatment in the hippocampus and entorhinal/piriform cortex of TE4 mice (Fig 3 A, B). Although we did not observe a significant reduction in IBA1 immunoreactivity (Fig 3A, C), CD68 immunoreactivity, a marker associated with phagocytic microglia, was significantly decreased upon poly(I:C) treatment (Fig 3A, D). Significantly reduced neurodegeneration and gliosis despite unchanged AT8 immunoreactivity suggest that the neuroprotective effect of intermittent poly(I:C) treatment is not primarily mediated by reducing the accumulation of phosphorylated tau. It has been previously shown that CD68 is upregulated in AD brain [38] and has been reported to be significantly elevated in PS19 mice [39]. We therefore interpret reduced CD68 immunoreactivity as reflecting reduced phagocytic microglial activity accompanying reduced neurodegeneration. Similarly, the reduction in GFAP immunoreactivity following poly(I:C) treatment indicates attenuated astrocyte reactivity also consistent with reduced neurodegeneration observed in these animals [40].

**Figure 3.**
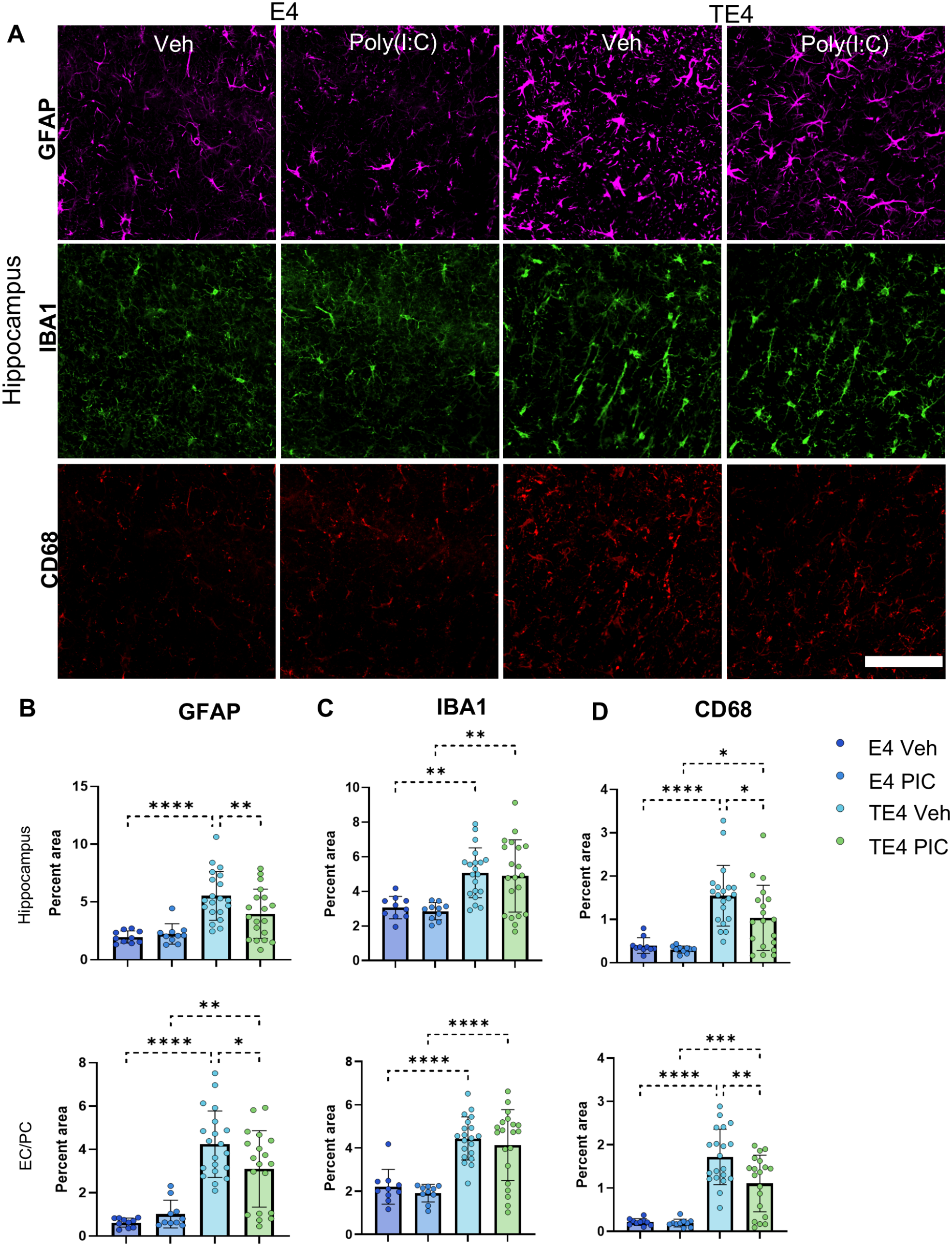
Intermittent Poly(I:C) administration significantly affects activation of microglia and astrocytes. Representative images of sections stained with GFAP, IBA1, and CD68 antibodies (scale bar 20 µm) (A). Quantification of the percentage of area covered by GFAP (astrocyte marker) (B), IBA1 (microglia marker) (C), and CD68 (microglial phagolysosome marker) (D) immunoreactivity in the hippocampus and entorhinal/piriform cortex (EC/PC). Data are expressed as mean ± SD; two-way ANOVA with Sidak’s multiple comparison test was used for all statistical analyses. *P < 0.05, **P < 0.01, ***P < 0.001, ****P < 0.0001.

### 3.4. Intermittent poly(I:C) administration markedly attenuates tau-induced differentially expressed genes (DEGs) in the hippocampus of TE4 animals

To further characterize the effects of intermittent poly(I:C) treatment on tau driven transcriptional profile, we performed bulk RNA sequencing (RNA-seq) of hippocampal tissue from E4 and TE4 mice treated with vehicle or poly(I:C). Using a threshold of 1.5-fold change and a Benjamini-Hochberg adjusted p-value < 0.05, no differentially expressed genes (DEGs) were detected between poly(I:C)- and vehicle-treated E4 mice (Fig 4A). Comparing vehicle-treated TE4 and E4 mice confirms that expression of the P301S tau transgene resulted in extensive transcriptional alterations (1897 DEGs) (Fig 4A, B). We identified 1640 upregulated DEGs associated, for example with responses to external stimuli, cell activation, inflammatory responses, leukocyte activation and cytokine production (Supp Fig 3A) as well as 257 downregulated DEGs associated with zymosterol metabolic processes, modulation of synaptic transmission and synapse organization (Supp Fig 3A). To test whether poly(I:C) treatment counteracts the tau-driven transcriptional program, we compared tau transgenic animals (TE4) treated with vehicle or poly (I:C) each relative to their genotype-matched E4 controls (E4 Veh and E4 poly(I:C) respectively) (Fig 4B and C). The tau associated transcriptional response contracted dramatically after poly(I:C): only 240 genes remained differentially expressed in TE4 PIC vs E4 PIC, compared with 1,897 in TE4 Veh vs E4 Veh. The two signatures were almost perfectly nested -239 of the 240 poly(I:C)-contrast genes (99.6%) were also significant in the vehicle contrast -indicating that poly(I:C) did not induce a new transcriptional response but rather suppressed the pre-existing tau signature (Fig 4A, E). Furthermore, direct comparison of poly(I:C)-treated to vehicle-treated TE4 mice (TE4 PIC vs TE4 Veh) identified 71 differentially expressed genes (29 upregulated, 42 downregulated) (Fig 4A, D). Consistent with the nested structure above, 62 of the 71 overlapped with the tau signature. Interestingly, 36 of the 1,640 genes upregulated by tau were responsive to poly(I:C) within tau mice, and all 36 were downregulated, i.e. poly(I:C) shifted these genes back toward, but not below, baseline. This indicates that intermittent poly(I:C) treatment produced detectable lasting hippocampal transcriptional changes only in the presence of tau pathology, detectable 15 days after the final administration.

**Figure 4.**
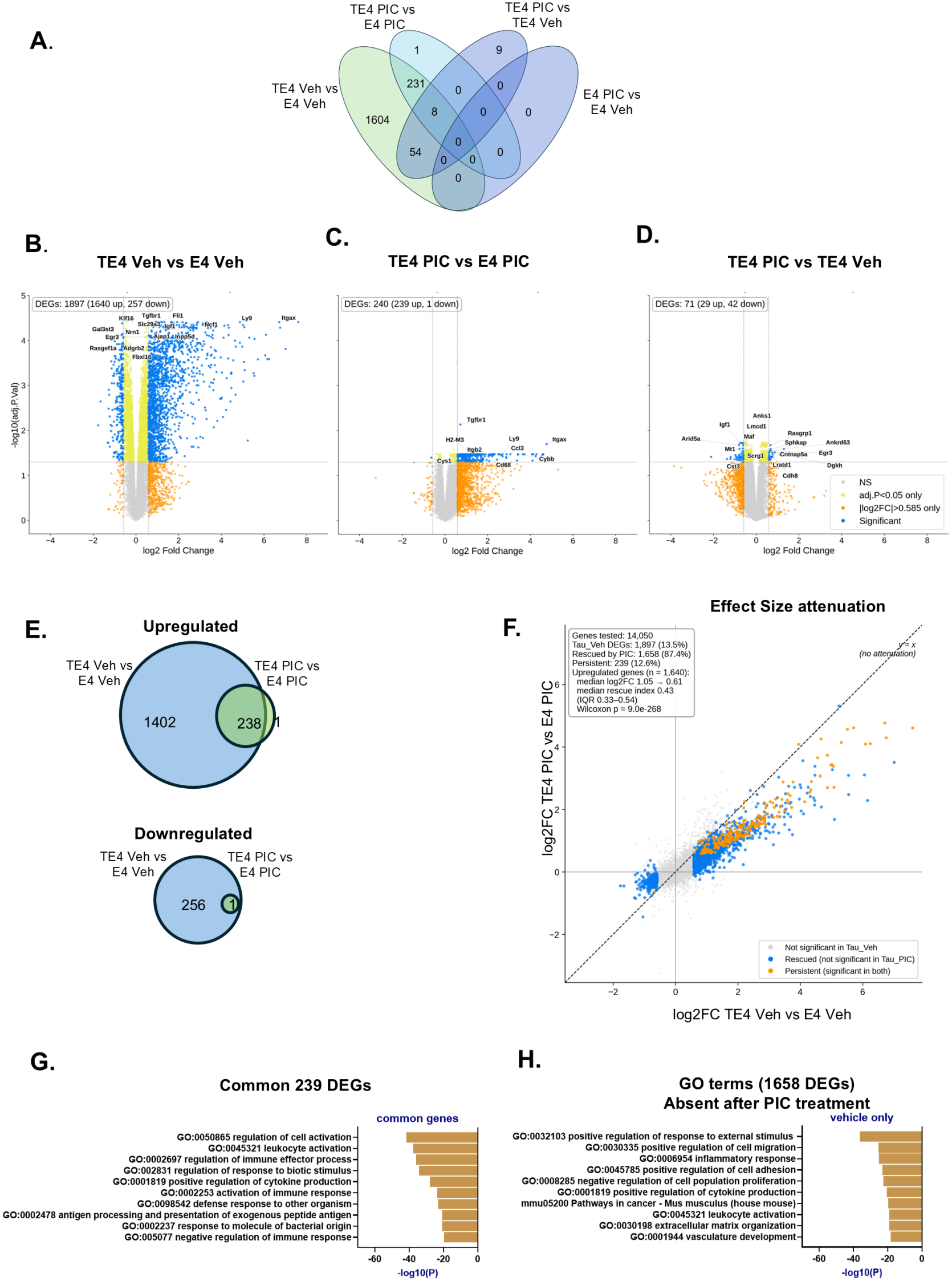
Intermittent poly(I:C) administration attenuates tau-induced differentially expressed genes (DEGs) in the hippocampus of TE4 animals. Venn diagram showing the number of DEGs affected by Tau in the vehicle and poly(I:C) treatment groups (A). Volcano plot showing 1897 DEGs associated with tau in the vehicle group (B) and 240 DEGs associated with tau in poly(I:C) group (C). Volcano plot showing 71 DEGs affected by poly(I:C) treatment in tau animals (D). Venn diagram showing the number of common upregulated and downregulated DEGs affected by tau in vehicle and poly(I:C) group (E). Effect size attenuation of tau-associated upregulated genes after intermittent poly(I:C) administration (F), showing attenuated/rescued genes as blue dots and persistent genes as orange dots. Common 239 DEGs (i.e., tau-driven DEGs unaffected in vehicle and poly(I:C) groups) classified into the top 10 GO and KEGG pathway/process enrichment terms (G). 1658 DEGs that were attenuated after poly(I:C) treatment are classified into the top 10 GO and KEGG pathway/process enrichment terms (H).

Binary overlap measures (Venn diagrams) are threshold-dependent: a gene can drop out of significance either because its effect size is genuinely reduced or because statistical power is lost, and the approach discards information about the magnitude of remaining change. To further understand and quantify the continuous attenuation by poly(I:C) treatment on tau driven transcription profile, we computed a per-gene rescue index for the 1,640 tau-upregulated genes: (1-log2FC TE4 PIC vs E4 PIC/ log2FC TE4 Veh vs E4 Veh). Both contrasts measure the tau effect as the TE4-E4 difference within each treatment; the ratio is the fraction of the tau effect that persists after poly(I:C) treatment, and the index is the fraction abolished. An index of 0 indicates no attenuation (the tau effect persists intact under poly(I:C)); an index of 1 indicates complete normalization to the E4 baseline. Poly(I:C) treatment reduced the median tau-induced log2 fold change from 1.05 to 0.61, corresponding to a median rescue index of 0.43 (interquartile range 0.33–0.54; Wilcoxon signed-rank test, P = 9.0 × 10−268) (Fig 4F).

The Gene Ontology (GO) analyses showed that intermittent poly(I:C) treatment did not alter tau-associated genes involved in regulation of cell activation, leukocyte activation, and immune effector processes (Fig 4G), whereas treatment causes attenuation of gene expression involved in response to external stimulus, cell migration, inflammatory response, cell adhesion and cytokine production (Fig 4H). Furthermore, we examined the effect of poly(I:C) treatment on individual genes in GO terms such as modulation of chemical synaptic transmission or some of the inflammatory/ immune effector genes. We found that GO term “modulation of chemical synaptic transmission” were downregulated in the vehicle-treatment group suggesting tau-mediated synaptic loss, whereas following intermittent poly(I:C) treatment these genes were no longer significantly downregulated (Supp Fig 3B). Additionally, intermittent poly(I:C) treatment downregulated several disease-associated microglia (DAM) genes which were upregulated in the presence of tau transgene in vehicle treated groups. [41, 42] (Supp Fig 3C). Genes in the). We also confirmed that the changes in DEGs and the associated tau-dependent neuropathology were not due to reduced expression of the human MAPT (tau) transgene (Supp Fig 3C).

To independently confirm selected RNA-seq findings, we quantified mRNA expression of several key innate immune and inflammatory genes by quantitative PCR (qPCR) in individual hippocampal samples (Supp Fig 3 E-N). In the vehicle-treated TE4 mice (TE4 veh) we observed upregulation of hAPOE, *Gfap, Cd68, Clec7a, Ch25h, Trem2, Il1b, Tnf, Tgf1b, Stat6*. Poly(I:C) treatment attenuated the expression of these genes (Supp. Fig 3 D-M). These results confirm our RNAseq data that intermittent poly(I:C) treatment profoundly attenuates the tau-associated transcriptional response in innate immune and inflammatory pathway genes in TE4 mice without producing a persistent transcriptional signature in E4 mice.

## 4. DISCUSSION

Our findings show that repeated, intermittent systemic TLR3/MDA5 activation with poly(I:C) produces an unexpected and durable neuroprotective response in a mouse model of tau-mediated neuroinflammation and neurodegeneration. Despite having little effect on phosphorylated tau accumulation, repeated intermittent poly(I:C) treatment significantly improved tau-mediated deficits in nest-building behavior, reduced tau-dependent hippocampal and cortical atrophy, reduced the number of GFAP-positive astrocytes and phagocytic microglia, and strikingly normalized the tau-associated transcriptional response.

At first glance, our findings appear to contradict existing literature. Sanford et al. (2024) showed that poly(I:C) evokes a marked type I interferon (IFN-I)-dependent cytokine response that enhances seeded tau aggregation in P301S neuronal cultures, and that aged P301S mice lacking IFNAR1 show approximately 80% reduced brainstem tau pathology [43]. Field et al. similarly reported that systemic poly(I:C) amplifies IFN-α/β and IL-1β responses in the diseased brain and exacerbates chronic neurodegeneration in the ME7 mouse model of prion disease [44]. The discrepancy likely reflects differences in dosing protocols: these studies report the consequences of acute or sustained innate immune activation, whereas our protocol delivers repeated, intermittent (widely spaced), transient activation, which we postulate reprograms the subsequent immune response to pathogenic tau. Direct support for this distinction comes from Wendeln et al., who showed that peripheral immune stimulation induces two epigenetically distinct, long-lasting states in microglia: trained immunity (produced by low-dose or single stimulation), which increases cerebral β-amyloidosis; and tolerance (produced by high-dose or repeated stimulation), which reduces it [15]. Consistent with this, two independent studies have reported that repeated poly (I:C) administration in APP/PS1 mice reduces amyloid pathology, shifts microglia from a damaging to protective phenotype, attenuates neuronal loss, and improves cognition; effects attributed to TLR3-specific TRIF signaling that preferentially activates IRF3 while suppressing NF-κB signaling [13, 14]. More broadly vaccines such as BCG and AS01-adjuvanted formulations trigger Toll-like receptors (TLRs) that induce durable functional reprogramming of monocytes, macrophages, and NK cells [45-47]. BCG vaccination restores pro-reparative myeloid functions and promotes remyelination in the aged CNS [45], demonstrating that peripheral immune training can reprogram brain-resident immune cells. Thus, the same innate immune stimulants can either be neurotoxic or neuroprotective depending on dose, timing, and disease context [13, 14, 44, 48, 49]. In the framework proposed by Wendeln et al.[15], repeated or higher-dose peripheral stimulation drives microglia into a tolerant epigenetic state, whereas a single low-dose exposure produces a trained, hyperresponsive state. Our poly(I:C) four-dose intermittent protocol markedly reduces innate immune gene expression, CD68 and GFAP immunoreactivity, and brain atrophy in TE4 mice, reminiscent of a tolerant phenotype. However, poly(I:C) treatment produced no detectable lasting transcriptional signature in the hippocampus of E4 mice. The treatment therefore does not appear to directly induce an anti-inflammatory program in the brain; rather, it alters how the brain’s innate immune system subsequently responds to pathogenic tau. Another central question is whether peripherally administered poly(I:C) crosses the blood-brain barrier and acts directly on cells of the central nervous system in our protocol regimen. It has been shown that poly (I:C) cannot access the brain due to its high molecular weight and charge but induces an indirect CNS activation via peripheral cytokines acting directly on cerebrovascular endothelial cells (CVE) which relay it further to brain cells, primarily microglia, astrocytes and oligodendrocytes [36, 44]. Whether poly(I:C)-mediated innate immune reprogramming can be safely used to treat tauopathies, such as AD, i.e., to prevent or limit neurodegeneration, will require further work to establish a reprogramming protocol that is neuroprotective and not neurotoxic. If intermittent TLR3/MDA5 stimulation can reset the innate immune pathway in tauopathies like AD, it would represent a novel therapeutic strategy fundamentally different from the anti-amyloid and anti-tau strategies currently being pursued.

## Supporting information

Singh et al Supplementary Materials

## Acknowledgements

We thank Dr. Jason Ulrich for comments on this manuscript. We thank the Genome Technology Access Center at the McDonnell Genome Institute at Washington University School of Medicine (NCI Cancer Center Support Grant #P30 CA91842) for help with genomic analysis.

## Conflicts of Interest

The authors (Manmeet Singh, Steven M Paul and Anil G Cashikar) declare the following competing financial interest(s): A provisional patent application related to the methods/compounds/discoveries reported in this paper has been filed.

## Funding Sources

This research was partly supported by funding from a grant from the National Institute on Aging of the National Institutes of Health under award number R01AG081419 (Cashikar AG).

## Consent Statement

No human subjects were involved in this study and consent was not necessary.

