## Supplementary material for "Intermittent Poly (I:C) treatment generates neuroprotective innate immunity against tau-dependent neurodegeneration": Singh et al Supplementary Materials

### Supp. Fig 1

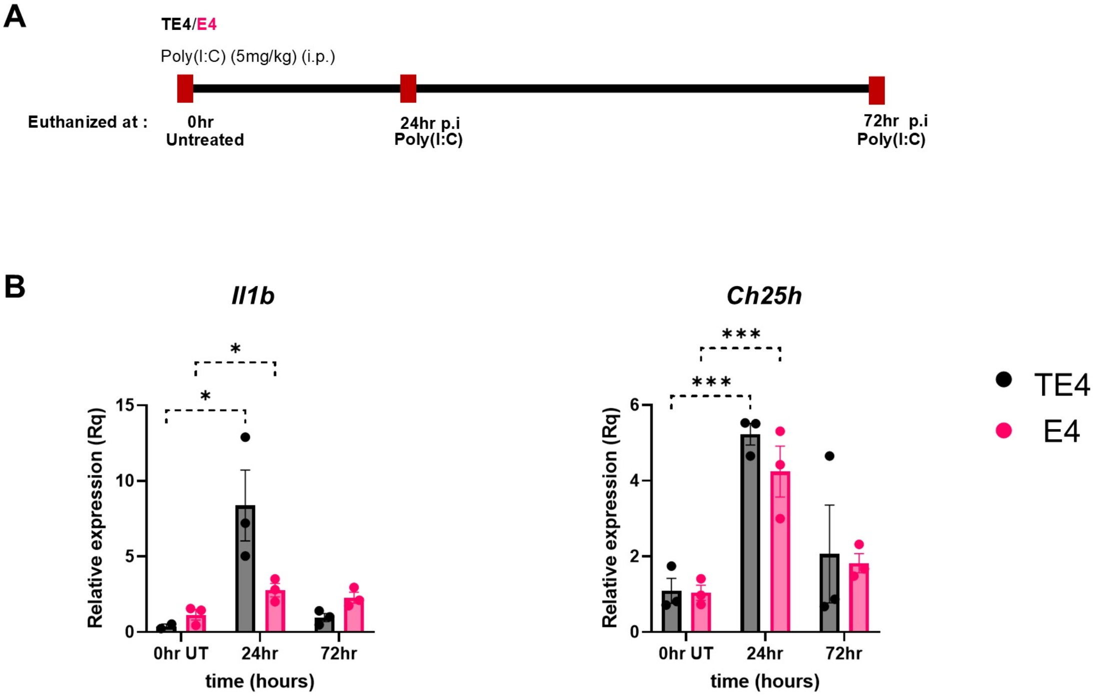


**Supp. Fig 1. Poly(I:C) administration upregulates expression of immune genes acutely at 24 h post-injection and returns to baseline by 72 h in hippocampal tissues.** Pilot experiment layout: TE4 and E4 animals (n=3) were injected with poly(I:C) and euthanized at 24 h and 72 h post-injection (p.i.), and an untreated control group at 0hr (A). qPCR gene expression of Il1b and Ch25h in hippocampal tissues (B). Statistical significance was measured using a one-way ANOVA, followed by Sidak’s multiple comparison test. *$P < 0.05$, **$P < 0.001$, ***$P < 0.0001$, ****$P < 0.0001$. ns, not significant.

Supp. Fig 2

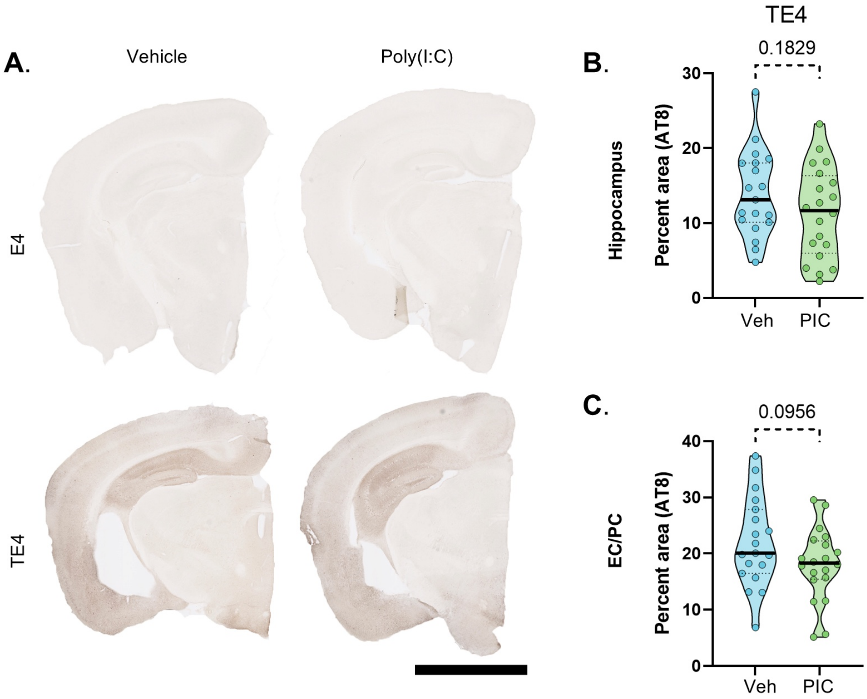



**Supp. Fig 2. Intermittent poly(I:C) administration has no significant effect on phospho-tau (Ser202/Thr205) immunoreactivity in female TE4 mice.** Representative immunohistochemistry images (scale bar, 2.5 mm) of 9-month-old vehicle- or poly(I:C)-treated E4 ($n = 10$ per group) and TE4 ($n = 20$ per group) mouse brain sections stained with AT8 antibody (A). Quantification of the percentage of area covered with the AT8 immunoreactivity in the hippocampus (B) and entorhinal/piriform (C). Data are expressed as violin plot with individual data points. The median is shown as a thick black line, and quartiles as thin dotted lines. Data were analyzed with unpaired Welch’s T-test. *$P < 0.05$, **$P < 0.01$, ***$P < 0.001$, ****$P < 0.0001$.

Supp. Fig 3

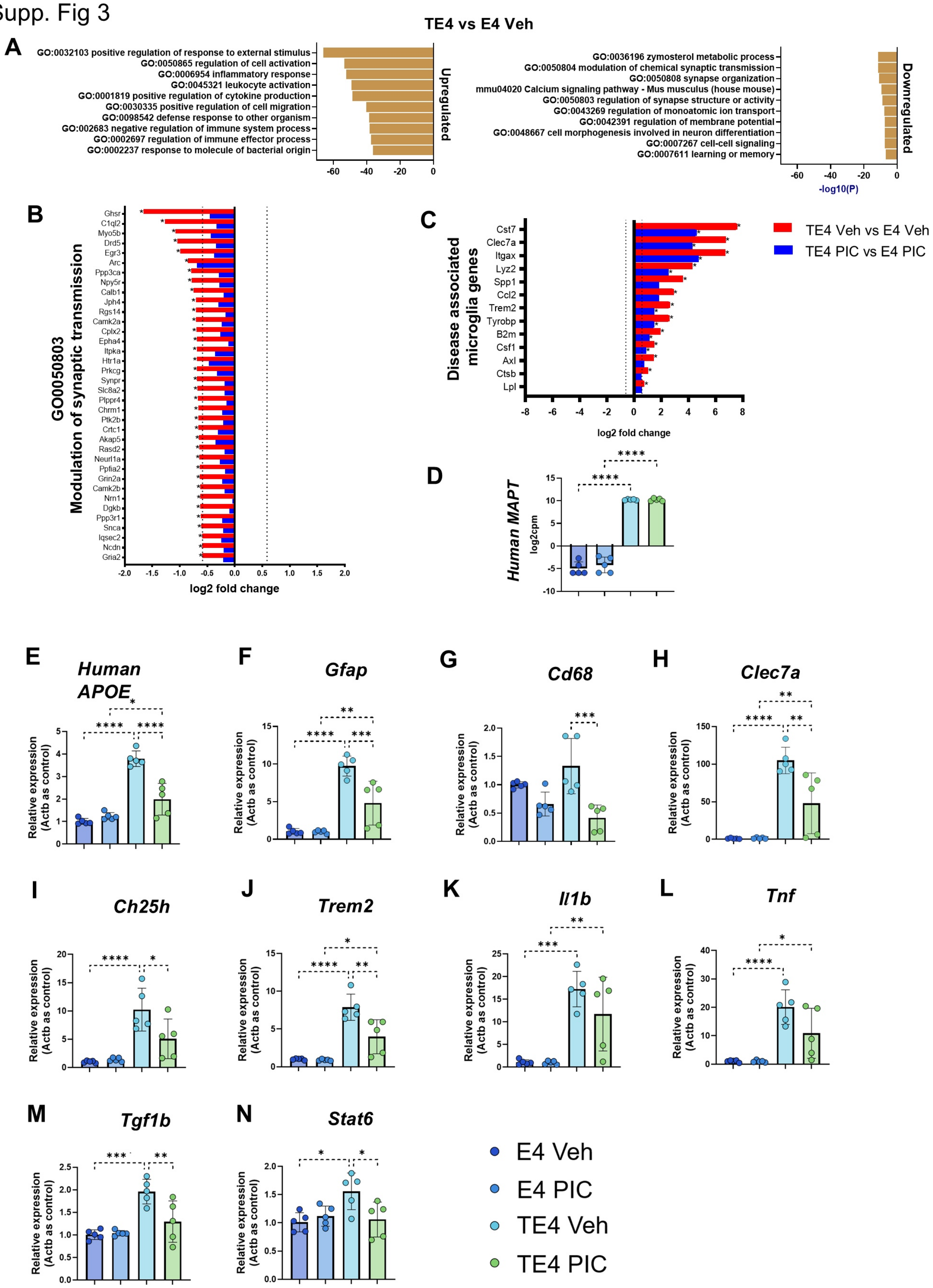


**Supp. Fig 3. Intermittent poly(I:C) administration attenuates expression of several tau induced genes.** Top 10 GO and KEGG pathway/process enrichment terms are shown for upregulated (A) and downregulated (B) DEGs in the presence of tau in the vehicle-treated group. Plot showing log2 fold change of GO term “modulation of chemical synaptic transmission” (B) and “disease associated microglia” genes (C). All TE4 animals have similar expressions of human tau transgene in RNA sequencing (D). mRNA expression of tau induced immune genes (human APOE, *Gfap, Cd68, Clec7a, Ch25h, Trem2, Il1b, Tnf, Tgfb1, Stat6)* in the hippocampus of TE4 animals (E-N) was assessed by qPCR. Bar plots represent mean of relative expression normalized to a house keeping gene, actin B (*Actb*) as the endogenous control gene. Two-way ANOVA with Fisher’s test was used to compare groups (p∗0.05–0.01; ∗∗0.01–0.001; ∗∗∗<0.001; ∗∗∗∗<0.0001).
